# The evolution of ancestral variation and geographic ranges across the phylogeny of fossil *Dendraster*

**DOI:** 10.64898/2026.12.11.773328

**Authors:** Michelle M. Su, Tomomi Parins-Fukuchi

**Affiliations:** Department of Ecology and Evolutionary Biology, University of Toronto, Toronto, Ontario, Canada M5S 3B2

## Abstract

Morphology and stratigraphy are increasingly combined to draw statistical phylogenetic inference in fossil clades. However, a more complete picture of evolutionary relationships requires that we also integrate geographic data and intraspecific variation into phylogenetic inference. Here, we construct a phylogeny of the Pacific sand dollar genus *Dendraster*, which has an extensively sampled Pliocene-Recent fossil record with robust geographic and stratigraphic data, as well as rampant polymorphism and intraspecific variation. We use a model of morphological evolution that explicitly accommodates polymorphic traits to infer phylogeny jointly from morphological, geographic, and stratigraphic data. The maximum likelihood tree topology resolves the long-lived and highly variable species *D. gibbsii* as ancestral to the majority of the other *Dendraster* species. The distribution of morphological variation in *D. gibbsii* and its descendants suggests a scenario where the characters displayed by later descendants were inherited from ancestral standing variation. In addition, the Plio-Pleistocene geographic expansion of the genus southward from central California into southern California and Baja California, Mexico appears to have occurred via independent colonization events involving multiple species, with some further in situ speciation in one southern lineage, whereas the later northward expansion involved solely the extant species *D. excentricus*. This study serves as a proof of concept and one novel approach to a total-evidence reconstruction of fossil phylogeny that illustrates how important evolutionary patterns bridging scales from population biology to phylogeny can be illuminated by integrating these diverse sources of information.

**Non-technical summary:** Even though species are highly variable (polymorphic), and geographic separation is believed to be an important factor involved in the formation of new species, most phylogenetic methods treat species as monomorphic, i.e., not variable, and do not include geography in the process of inferring relationships. In this study, we incorporate all these sources of information to reconstruct a phylogenetic tree for extinct and living *Dendraster*, a group of sand dollars living along the Pacific coast of North America. We find that one highly variable and long-lived species, *D. gibbsii*, is inferred to be the ancestor of almost all other *Dendraster* species. The variety of outline shapes seen in *D. gibbsii* includes forms seen in later descendant species, suggesting that they were inherited from the variation that was present in the ancestral *D. gibbsii* rather than appearing for the first time in the descendant species. Finally, it appears as though the initial southward spread of the group from central California into southern California and Baja California, Mexico involved multiple independent movements of different species, in addition to some new species originating from within these southern areas, in contrast to the later northward spread of the group, which only involved a single species, *D. excentricus.* This study serves as a proof of concept for how morphology, stratigraphy, and geography can all be utilized to reconstruct phylogenetic relationships, and illustrates some of the evolutionary patterns observable by combining these different sources of information, patterns that can shed light on how processes acting at the population level shape larger patterns over millions of years and across species.

## Introduction

Systematics and phylogenetic reconstruction are inherently historical practices, demanding that we infer past evolution using only data available to us in the present. For fossil taxa, this includes morphological, stratigraphic, and geographic information, each of which can illuminate different aspects of the evolution and splitting of lineages. Historically, paleobiologists have integrated multiple lines of evidence to make qualitative hypotheses about taxonomic relationships, and modern paleontological systematics has gradually incorporated these diverse lines of evidence as quantitative methods have matured.

Morphological data was the first to benefit from this growth. While parametric models of morphological evolution have lagged behind those used for molecular data, work over the past several decades, largely based on the “Mk” model introduced for morphological phylogenetics by Lewis (2001), has contributed a range of approaches facilitating model-based phylogenetic inference from morphological characters (Wright and Hillis 2014). Further advances have expanded this repertoire. This includes methods that partition morphological matrices to allow for heterogeneity in evolutionary rates among different anatomical regions (Tarasov and Génier 2015), relax the common assumption of symmetrical transition rates between character states (Wright et al. 2016), and explicitly model the evolution and inheritance of polymorphisms (Parins-Fukuchi 2025).

Stratigraphy has also been an essential pillar for proposing and evaluating relationships, particularly for fossils, and the marriage of morphology and stratigraphy has been a great boon to paleontological phylogenetics (Gingerich 1979; Huelsenbeck and Rannala 1997; Wagner 1998; Fisher 2008; Stadler et al. 2018). As the processes governing the stratigraphic distributions and durations of taxa are separate from the evolutionary processes governing trait distributions across them, stratigraphy can act as an independent, corroborating source of evidence for hypothesizing relationships (Fisher et al. 1994; Webb 1994; Fisher 2008). The incorporation of stratigraphic data also enables paleobiologists to consider the possibility that some sampled taxa could represent direct and/or indirect ancestors of other taxa in the tree (Paul 1992; Foote 1996), which is most likely a reasonable interpretation of the fossil record (Wagner and Erwin 1995).

Finally, the fossil record also contains information on the geographic distributions of taxa. The geographic continuity and discontinuity of populations has long factored into the qualitative delimitation of taxonomic units <u>(e.g., Mortensen 1903; Mayr 1954; Cheetham 1968; Eldredge 1972; Westrop et al. 2018)</u> but is more rarely used in statistical phylogenetic inference. Modern, phylogenetics-informed biogeography generally involves mapping geographic ranges a posteriori onto a preexisting tree inferred from morphological and/or molecular data (Landis et al. 2021).

Despite this convention, geographic data could, in principle, participate alongside morphological and stratigraphic data in phylogenetic inference, given that shifts in geographic range size and location are deeply important as precursors to and correlates of speciation (Mayr 1947). Recent work in this vein has made use of the “Dispersal-Extirpation-Cladogenesis” (DEC) model (Ree and Smith 2008) to jointly model the evolution of biogeographic ranges alongside other ecological and molecular data to infer the phylogeny of *Viburnum* (Adoxaceae) (Landis et al. 2021).

The integration of first stratigraphy, and now geography, into phylogenetic inference alongside molecular and morphological data reflects a movement toward more realistically portraying species as composite entities spread out through time and space. The heterogeneity of species is further exemplified by the pervasiveness of intraspecific variation, in the form of polymorphism, in phylogenetic datasets, both molecular and phenotypic (Garbin et al. 2018).

This can present methodological challenges, as phylogenetic analyses typically require or assume that species be treated as monomorphic units. However, the extent of intraspecific variation is not trivial, often matching or exceeding the divergence between species (Stanton et al. 1979; Garamszegi and Møller 2010; Des Roches et al. 2017), and often being maintained over geological timescales (Diver 1929; Owen 1966; Orlando et al. 2002; Eckhardt 2003, Parins-Fukuchi 2026*a*) and inherited at speciation to result in shared polymorphisms across a clade (Klein et al. 1998; Kliman et al. 2000; Bouillé and Bousquet 2005; De Baets et al. 2015).

Practically, the omission of polymorphism, whether deliberate or not, can result in worse phylogeny estimation (Wiens and Servedio 1997; Watanabe 2016). More conceptually, the reality of species is that they are variable, and many of the forces acting on populations, including during speciation, leave their mark on the variation they display <u>(e.g., Kliman et al</u>. <u>2000; Takayama et al. 2015)</u>. As a result, capturing variation is instrumental to a proper understanding of how species evolve and diverge.

Intraspecific variation is also deeply intertwined with geography. Variation structured across a species’ range is very common and has high potential as a precursor to speciation (McLean and Stuart Fox 2014; Seeholzer and Brumfield 2023). Variation and geographic range size are also both associated with species longevity (Wagner and Erwin 1995; Liow 2006) and diversification rate (Jablonski and Roy 2003; Webster 2007; Heuer et al. 2024), and are thus pertinent to questions about macroevolutionary diversification and phylogeny. Integrating variation and geography into phylogenetic inference may help us to interpret the evolutionary of history of species as what they really are, populations composed of individuals. Fully adopting such a framework could facilitate links across scales ranging from population processes to phylogeny and macroevolution, a longstanding goal in evolutionary biology.

The sand dollar genus *Dendraster* (Dendrasteridae; Clypeasteroida: Echinoidea) offers a compelling study system in which to explore the potential for geography and intraspecific variation as participants in phylogenetic inference. *Dendraster* is a peculiar clade, unique among sand dollars for their “eccentric” morphology, or posterior displacement of the apical system, which houses the respiratory and reproductive structures. This morphological innovation allows members of this group to stand upright in the sand and access a new niche as suspension-feeders, in contrast to the typical sand dollar habit of lying flat in the substrate and deposit-feeding (Timko 1976). Dendrasteridae originated during the earliest Pliocene (∼5 Ma) in what is now California’s Central Valley, and has since expanded along the Pacific coast of North America through the Quaternary, ranging from Alaska to Baja California in the present day (Beadle 1991). Though the majority of dendrasterid species are extinct and known only from fossils, three named species remain extant: *D. excentricus, D. terminalis,* and *D. vizcainoensis*. Dendrasterid fossils are abundant and well-preserved, so much so that they have historically been used as index fossils. As a result, they are likely to provide relatively complete and high-quality stratigraphic and geographic data. The high quality of their fossil record also increases the likelihood of representatively sampling species’ geographic ranges (Darroch and Saupe 2018) and of sampling direct or indirect ancestors (Foote 1996; Parins-Fukuchi and Saulsbury 2025).

These properties mitigate some of the uncertainty involved in inferring past events and make *Dendraster* a promising candidate for an integrative phylogenetic analysis that combines morphological, stratigraphic, and geographic evidence.

To date, there has been no quantitative phylogenetic analysis published for fossil and living Dendrasteridae, and many relationships remain uncertain. The most thorough analysis was a morphological study that included only the three extant species (Mooi 1997). Fortunately, there is a rich body of palaeontological work from the 20^th^ century, characterizing variation within and between populations <u>(e.g., Stanton et al. 1979; Nakamura 1995)</u>, describing patterns of variation across time and space <u>(e.g., Raup 1956; Durham 1978; Nakamura 1995</u>), speculating on the ecological significance of morphological traits (e.g., <u>Stanton et al. 1979</u>), and hypothesizing relationships based on morphological, stratigraphic, and geographic information (<u>e.g., Kew 1920</u>; <u>Woodring et al. 1940; Wagner 1970)</u>, that can act as a foundation upon which to build. Constructing a phylogeny of *Dendraster* will expand the possibilities for integrating this wealth of information with developmental, physiological, and ecological insights gleanable from living representatives, opening new opportunities for the study of general deep-time evolutionary processes in real populations, while also shedding light on the evolutionary history of an odd, eccentric clade of echinoids.

In this study, we integrate morphological, stratigraphic, and geographic data to reconstruct the first comprehensive phylogeny of living and fossil *Dendraster* within a likelihood framework. Looking at this reconstructed phylogeny, and the distribution of morphological and geographic data on it, we seek to uncover patterns in 1) the distribution of intraspecific variation between inferred ancestors and descendants, and 2) the diversification that occurred in tandem with the geographic expansion of *Dendraster* across the North American Pacific coast. By considering the aspects of species that capture their morphological heterogeneity and spread through space and time, we can deepen our understanding of the actual processes that could have governed the evolution of new lineages in *Dendraster*. In turn, these insights can contribute to our understanding of the processes and patterns shaping biological diversification more broadly across the tree of life.

## Methods

### Dataset

Our dataset comprises 12 species of *Dendraster*. Two of these are extant and represented by both fossil and recent data, while the remaining ten are known only from fossils. Note that the name “*Dendraster”* is also used herein for species historically placed in another genus, “*Merriamaster.”* The *Merriamaster* forms are characterized by a paedomorphic morphology, possessing such traits as lesser eccentricity, more inflated and elongated tests, proportionally larger spines and tubercles, and less-developed food grooves. It was previously believed that *Merriamaster* might be a sister genus to *Dendraster*; however, it is now generally accepted that *Merriamaster* originated from within *Dendraster*, necessitating synonymy of the two genera under the name *Dendraster* (Mooi 1997).

There is much taxonomic uncertainty within *Dendraster*. We selected a set of operational taxonomic units (OTUs) based on a detailed literature survey that we believe are representative of the species that have been used in research throughout the 20^th^ century. We focused primarily on including the fossil species that are abundant and well-described. Species that are sparsely sampled from a single locality and/or fall within the morphological and geographic range of existing, better-described species were either omitted or collapsed into another species where appropriate. One extant species, *D. terminalis*, is excluded, as it is morphologically quite different from all other *Dendraster,* perhaps even bearing a greater resemblance to the northwestern Pacific genus *Scaphechinus*, though a taxonomic reassessment for this species is beyond the scope of the present study. Note that although *D. gibbsii* and *D. coalingansesis* have been suggested to be a single species, as they display continuous intergrading morphological variation, as well as stratigraphic and geographic overlap (Stanton et al. 1979), they are treated as separate taxonomic units here, as the names still refer to recognizable morphological extremes on a continuum, and most historical literature has treated them as separate species. Their many respective subspecies are here subsumed into only the two, highly polymorphic, taxonomic units. A complete description of decisions regarding OTUs is available in the supplement. Finally, though the closest relative of Dendrasteridae has been highly debated, it is now generally agreed upon by morphological and molecular evidence that Dendrasteridae is closely related to or even evolved from within Echinarachniidae (Durham 1955; Durham et al. 1966; Mongiardino Koch et al. 2022; Lee et al. 2023). We have thus chosen the echinarachniid species *Echinarachnius parma* to serve as the outgroup here.

Our data matrix includes 41 morphological characters. We assigned character states based on species descriptions in the taxonomic literature, corroborated with firsthand observations of specimens housed in the Natural History Museum of Los Angeles County Invertebrate Paleontology (LACMIP) and the University of California Berkeley Museum of Paleontology (UCMP) collections. Polymorphic characters were coded as such, with special attention paid to capturing morphologies represented by different subspecies. A full character matrix and character descriptions are available in the supplement.

Stratigraphic and geographic data were also gathered from the literature, as well as from the collecting and locality data accompanying LACMIP and UCMP specimens. Stratigraphic data represent the approximate first and last sampled occurrences of each taxon. Species occurrence ages were first coded discretely based on the International Chronostratigraphic Chart (ICC) v. 2026 stages assigned to formations from which they were collected (Cohen et al. 2025). These discrete data were then translated into continuous time based on the numerical ages of the start of the earliest and end of the latest ICC stages in each taxon’s duration. Geographic occurrences were grouped into four regions arranged in a latitudinal gradient along the Pacific Coast of North America, delineated based on the spatial clustering of collecting localities, paleoclimatic information, and reconstructions of the California coastline in the Pliocene and Pleistocene (Hall 2002) (Fig. 1). Region 1 is at the highest latitude, ranging from the San Francisco Bay Area up to Alaska. It is defined as a single region despite the broad latitudinal range as all occurrences north of the Bay Area are of a single species, the extant *D. excentricus*, rendering further subdivision redundant. Region 2 represents central California, which includes recent coastal localities in addition to inland fossil localities from the Coalinga district. Region 3 represents Southern California, and Region 4 represents Baja California and Baja California Sur, Mexico. The geographic data are based on the present locations of collecting localities. As the temporal scope of this taxon is relatively short (∼5Myr) and ranges up to the present, data from the present day should be a fair approximation for historical distributions. A full list of literature sources consulted for morphological, stratigraphic, and geographic data are available in the supplement.

**Figure 1:**
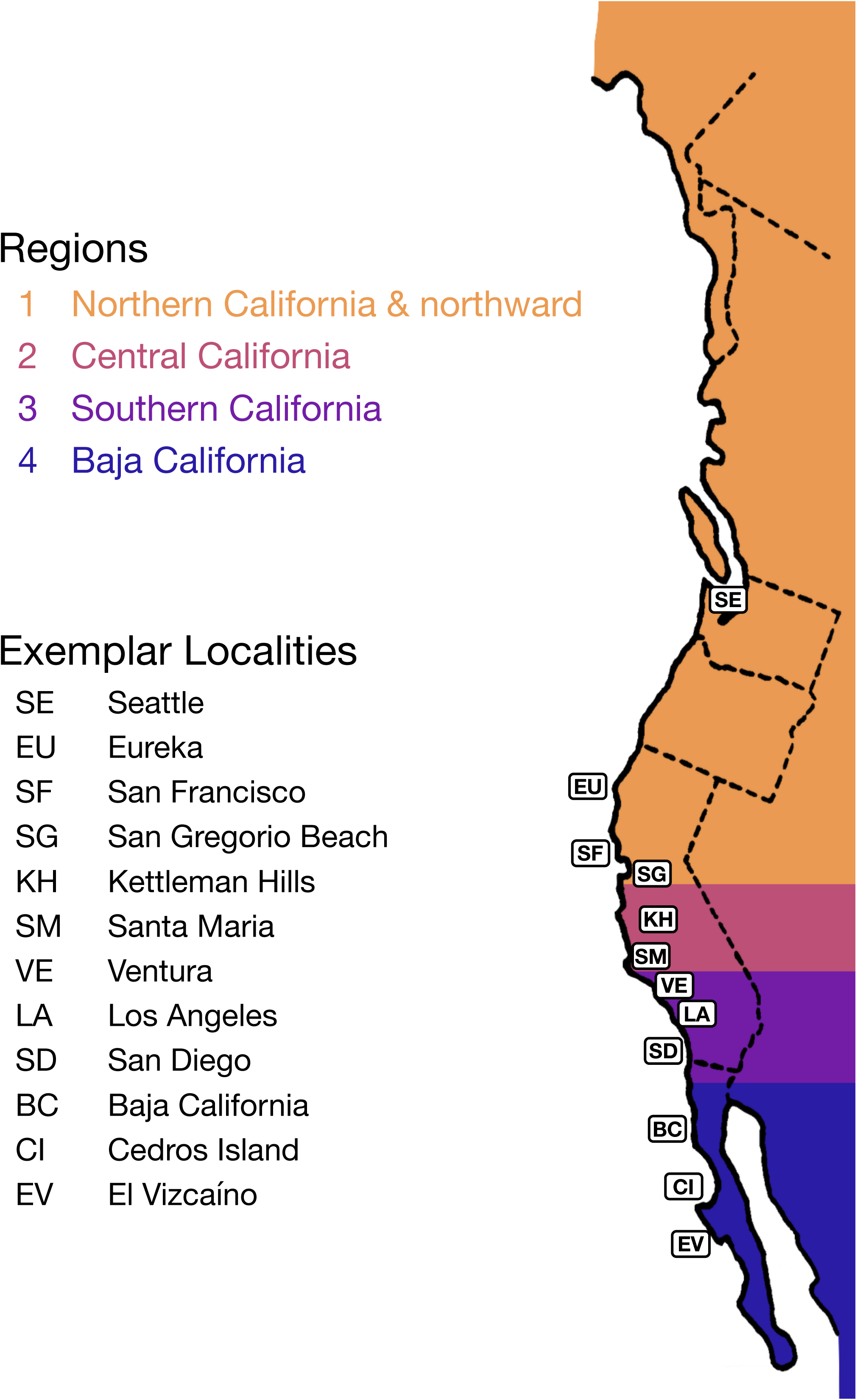
Map of the Pacific Coast of North America with geographic regions coloured and exemplar collecting localities marked. Map outlines adapted from Beadle (1991).

### GLC model

The model of morphological evolution used here is the “Gain-Loss-Cladogenesis” (GLC) model developed by Parins-Fukuchi <u>(2025)</u>, which describes the evolution of polymorphic morphological traits. Dendrasterids display a large amount of intraspecific variation that is at once biologically fascinating and taxonomically frustrating. This breadth of variation, and the considerable overlap between taxa, have confounded previous attempts to reconstruct their relationships (Raup 1956), and an approach that can accommodate this variation is most likely necessary. Despite the ubiquity and evolutionary importance of intraspecific variation, most phylogenetic methods ignore polymorphisms or treat them as uncertainty. GLC more realistically describes morphological evolution by explicitly modelling the evolution and inheritance of polymorphisms. What follows is a very brief overview of the model; for the full mathematical and statistical details, readers are advised to consult Parins-Fukuchi <u>(2025</u>).

The GLC model is adapted from the “Dispersal-Extinction-Cladogenesis” (DEC) model for biogeographic range evolution (Ree and Smith 2008), an approach that treats geographic range as a character and the occupancy of multiple biogeographic areas as a parallel to the possession of multiple character states, i.e., polymorphism. GLC describes the evolution of a character with both anagenetic (within-lineage) and cladogenetic (at speciation) components. The anagenetic component is a stochastic, time-dependent Markov process involving the “gain” of new character states and the “loss” of existing character states over a lineage’s duration. We assume that the sampled character states for a fossil taxon represent its condition at the midpoint of its duration, as empirical evidence suggests that species are generally most abundant, and therefore most likely to be sampled, near the middle of their temporal ranges (Foote 2007; Foote et al. 2007). For extant taxa, we assume that the sampled character states represent its condition at the end of its duration. At all other time points in a taxon’s duration, including at its start, end, and at proposed cladogenetic events, the set of character states is assumed to be unknown. These timepoints divide taxon durations into fragments, and for each fragment, anagenetic likelihoods for transitioning from the set of states at one timepoint to another set of states at the next are calculated. Transition probabilities depend on the duration of the branch length over which the transition is occurring and the instantaneous rates of state gain and loss. When the set of states at the start or end of the fragment is unknown, likelihoods are calculated for each possible transition scenario, weighted by the marginal likelihood of each possible set of states. Transitions can occur only through the gain or loss of one state at a time, such that transitioning from one monomorphic state to another implies first transitioning to an intermediate polymorphic state. In this implementation, the instantaneous rates of gain and loss are assumed to be the same for all branches of the tree for all characters.

The cladogenetic component is modelled as an instantaneous process in which a descendant taxon inherits some subset of the character states present in its ancestor at the time of cladogenesis, up to and including all of them. Each of the inheritance scenarios for a given set of ancestral states is weighted equally. As the set of character states present in the ancestor at the time of speciation is unknown, and each entails a different complement of inheritance scenarios, the anagenetic transition probabilities along the descendant branch for each inheritance scenario are also marginalized over the possible sets of ancestral states at the time of speciation. The likelihood of a tree under GLC is calculated independently for each character. Traversing up the nodes of the tree toward the root, likelihoods are calculated at each cladogenetic event from youngest to oldest. The conditional likelihoods for each character state are weighted at the root by their probability of giving rise to the data (Fitzjohn et al. 2009) and summed to yield the likelihood for each trait. Individual trait likelihoods are multiplied to yield the full tree likelihood for all traits.

### Stratigraphic Model

The model of stratigraphic preservation used here is a simple Poisson model with a single parameter describing a constant rate of fossil preservation, first introduced by Huelsenbeck and Rannala (<u>1997</u>), and hereafter referred to as “HR97”. Stratigraphic gaps in sampling may be implied by a given tree topology. Functionally, the HR97 model favours a topology that minimizes the amount of implied unsampled time. The likelihood of a tree under the HR97 model is estimated as the probability, for each branch, of observing a given number of fossils that includes the first and last sampled occurrences, over the branch duration implied by the structure of the tree. The likelihood is maximized when the estimated origination and extinction times for a taxon are as close to that taxon’s observed first and last occurrences, respectively, as possible. For more details on the stratigraphic model, consult <u>Huelsenbeck and Rannala (1997)</u> and <u>Parins-Fukuchi (2025</u>).

### Tree searches

The overall tree likelihood is the joint likelihood under both GLC and HR97. As different tree resolutions may have different numbers of free parameters owing to variation in the number of sampled taxa proposed to be ancestors, support for competing tree topologies is quantified with the Akaike Information Criterion (AIC) score. The simple tree search algorithm uses a modified subtree-pruning-regrafting procedure, where nodes, and their subtending subtrees, are pruned randomly and sequentially regrafted to all possible reattachment points. The AIC is calculated for the tree resulting from each reattachment, and whichever reattachment point improves the AIC the most is retained. This procedure is repeated until the AIC stops improving, and the final tree is taken as the maximum likelihood tree topology. For more details on the tree search, consult <u>Parins-Fukuchi (2025)</u>.

To compare the results achieved with and without geographic data, we performed two tree searches, one with the geographic character added to the dataset, and one without it. For both tree searches, the GLC model is applied to the 41 morphological characters. In the tree search that includes geographic data, geography is included as a character in the morphological matrix, so that the GLC model is applied to 42 characters in all. Ideally, rates of gain and loss would be estimated separately for morphological and geographic data. However, it was not possible to identify rates for geography alone due to the small pool of species in the dataset, and so geography was included in the morphological matrix. Since character and range evolution should be sufficiently analogous for methods applied to one to inform the development of methods applied to the other (Ree and Smith 2008), and since it is unlikely that adding a single geographic character will override the signal present in the other 41 morphological characters, combining the data seems like a reasonable course of action at present. Future extensions that estimate separate rates of gain and loss for geographic regions, that model a set of cladogenetic inheritance scenarios that are specific to biogeographic range evolution, and that account for asymmetry in the accessibility of colonizing different regions, would be natural next steps for this method.

### Tree support

To assess the relative support for the best trees obtained from each tree search, we used an approach based on Akaike weights as implemented by <u>Parins-Fukuchi (2025)</u>. From each tree search, we retained a list of unique tree topologies and their respective AIC values. The relative likelihood for each tree topology is calculated as the difference between the AIC of that tree and the AIC of the maximum-likelihood (ML) tree. A topology’s relative likelihood, divided by the sum of the relative likelihoods for all trees, gives that topology’s AIC weight. We retained the best topologies up to a cumulative AIC weight of 95% for use in subsequent analyses, including calculating the support for each node (see below).

### Node support

Akaike weights were used to quantify support for each node in the ML tree topology. A topology is subdivided into a series of bipartitions at each node represented by a sampled taxon. These bipartitions separate all the taxa that descend from a given node, directly or indirectly, from the taxa that do not. For a given node in a topology, node support is defined as the sum of the Akaike weights of the trees containing that particular bipartition. The node support values were calculated based on the list of best tree topologies up to a cumulative AIC weight of 95%. The support value can be interpreted as the relative support among the topologies that the taxa descending from a particular node descend from that node, directly or indirectly, rather than from some other outside node, regardless of the finer branching structure within the clade subtending the node of interest. That is to say, a bipartition can be comprise multiple different resolutions that all contribute to the support for it.

## Results and Discussion

The tree topology obtained from this analysis represents the first formal, model-based reconstruction of phylogenetic relationships in *Dendraster*. The tree searches conducted with and without geographic data yielded identical maximum likelihood topologies. However, node support values (Fig. 2) and topologies in tree-space around the optimal tree (Figs. S1, S2) differed slightly between the two treatments. The resolutions of and support for each node, and their implications for the evolutionary history of *Dendraster*, are discussed in more detail below.

**Figure 2:**
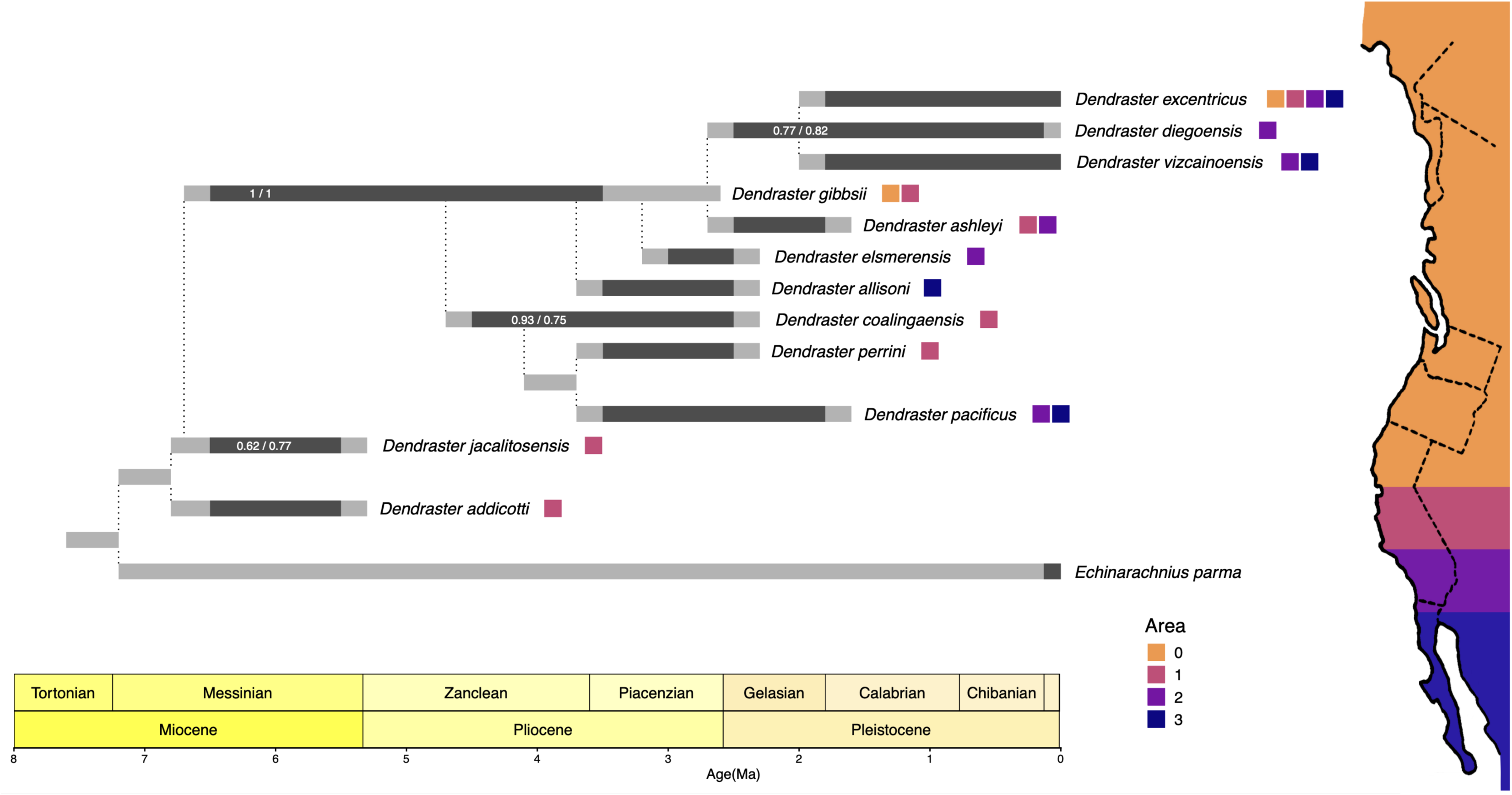
Best-supported *Dendraster* phylogeny depicting stratigraphic ranges and geographic regions occupied for each species. Dark grey bars represent sampled stratigraphic ranges for each species, light grey bars represent inferred durations. White text on the bars represents node support values based on tree topologies retained from the tree search up to an accumulated 95% AIC weight, for the searches with/without geography.

### The relationships of early Dendraster

The best-supported topology resolves *D. addicotti* as the first divergence from the rest of *Dendraster,* and sister to *D. jacalitosensis. D. jacalitosensis* is then resolved as the ancestor of *D. elsmerensis* and *D. gibbsii,* the latter with its subtending clade, with a moderate degree of support (node support = 0.62 with geography, 0.77 without geography) (Fig. 2). The second-best tree from the search including geography is almost identical to the best-supported topology, differing only in the resolution of this particular bipartition, with *D. gibbsii* and its subtending clade resolved as descending from *D. addicotti* rather than *D. jacalitosensis* (Fig. S1a).

A close relationship between *D. addicotti* and *D. jacalitosensis* is supported by Wagner’s (<u>1970</u>) observation of two features of *D. addicotti* that are unusual for *Dendraster* but shared with *D. jacalitosensis*: notching of the posterior margin and seven, eight, or, rarely, nine plates between the tips of the petals and the margin on the aboral surface. These two species are roughly the same age and from neighbouring localities, being from Early Pliocene strata of the Pancho Rico Formation near San Benito and Jacalitos Formation near Coalinga, respectively. It might even be possible that these two named taxa are actually populations of a single species, given their temporal co-occurrence and geographic proximity, and the fact that most, if not all, of the traits that distinguish them, including the degree of eccentricity, height of aboral profile, width of poriferous zones, and presence or absence of posterior interradial notch, often vary within other *Dendraster* species (Raup 1956; Wagner 1970; Stanton et al. 1979; Mooi 1990). From the tree search performed with geography, the lower support for this node relative to others appears to be due to support being split among *D. jacalitosensis* and *D. addicotti* as the putative ancestor of *D. gibbsii* and its subtending clade in the first– and second-best topologies, respectively, suggesting that the two are highly similar, potentially interchangeable forms. However, a detailed assessment of the validity of the two species is beyond the scope of the current investigation.

The ancestor-descendant relationship between *D. jacalitosensis* and *D. gibbsii* recovered in the best tree is consistent with their geographic proximity in the Coalinga district of central California and their temporal overlap in the earlier portion of *D. gibbsii*’s duration. Further, there are several younger *D. jacalitosensis* specimens with traits more typical of *D. gibbsii,* being slightly heavier, more eccentric, and less angular in outline (Wagner 1970), which could be representative of a transitional form between the two species.

### The “Merriamaster” clade

Both tree searches recover a highly supported clade comprising the *“Merriamaster”* forms, *D. perrini* and *D. pacificus,* as sister taxa subtending a hypothetical ancestor descended from *D. coalingaensis* (node support = 0.93 with geography, 0.75 without geography) (Fig. 2). “*Merriamaster*” was initially described as a sister genus to *Dendraster* within the family Dendrasteridae. However, later work asserted that it is more likely that *“Merriamaster”* evolved from within *Dendraster* (Mooi 1997), necessitating synonymy of the two genera. The tree resolution obtained here supports this latter view, recovering *“Merriamaster”* as nested firmly within *Dendraster*.

The position of the *“Merriamaster”* forms as descending from *D. coalingaensis* is consistent with previous work. Kew’s <u>(1920</u>) proposed phylogeny of *Dendraster* includes a lineage of ancestor-descendant relationships leading from *D. gibbsii* to *D. coalingaensis* to *D. perrini*. Morphological similarity has been noted between typical *D. perrini* and some smaller, less eccentric, and more inflated individuals of *D. coalingaensis* (Grant and Hertlein 1938; Wagner 1970), so much so that some authors have previously classified *D. coalingaensis* as a species of “*Merriamaster”* (Grant and Hertlein 1938). *D. coalingaensis* and *D. perrini* also co-occur geographically in the Coalinga district of California’s Central Valley, where strata that contain *D. perrini* tend to be found in the same and overlying strata as those containing *D*. *coalingaensis* (Woodring et al. 1940). Thus, an ancestor-descendant relationship between *D. coalingaensis* and the “*Merriamaster*” species *D. perrini* is consistent with previous evidence. The other species, *D. pacificus,* does not overlap spatially with *D. perrini* and *D. coalingaensis*, and is instead found in southern California in strata from Pacific Beach, San Diego, and Cedros Island, Baja California (Kew 1920; Grant and Hertlein 1938; Hertlein and Grant 1960), potentially representing an instance of speciation coinciding with a dispersal event, though the much sparser sampling of *D. pacificus* makes interpretation of its distribution more challenging.

### *The* D. diegoensis *clade*

The best tree topology shows high support for *D. diegoensis* being the ancestor of both *D. excentricus* and *D. vizcainoensis* (node support = 0.77 with geography, 0.82 without geography), which is consistent with much existing morphological, geographic, and stratigraphic evidence, including the existence of intermediate forms. A close relationship between *D. diegoensis* and *D. excentricus* has already been suggested based on their morphological similarity, and Wagner <u>(1970</u>) has stated that very large, aborally domed specimens referred to *D. diegoensis* by various authors are strikingly similar to some large specimens of *D. excentricus*. In fact, the original description of *D. diegoensis* by Kew <u>(1920</u>) was based on specimens originally attributed to *D. excentricus* by Clark and Twitchell <u>(1915)</u>. Grant and Hertlein describe the two species as being very close, even tentatively suggesting that *D. diegoensis* may be a subspecies of *D. excentricus*. Both species have been collected from Pleistocene strata in southern California, and these represent the earliest known occurrences of *D. excentricus*’ from its Pleistocene-Recent duration, making it plausible for *D. diegoensis* to have given rise to *D. excentricus*.

Even more abundant evidence exists linking *D. diegoensis* and *D. vizcainoensis.* Grant and Hertlein <u>(1938)</u> described the subspecies *D. vizcainoensis* ssp. *similaris* from the late Pleistocene near Long Beach, California, characterized by traits that ally it with both *D. vizcainoensis* and *D. diegoensis*. This subspecies possessed a highly domed test, a characteristic shared by both species, but a larger body size, typical of *D. diegoensis,* and lesser eccentricity, typical of *D. vizcainoensis*. *D. vizcainoensis* ssp. *similaris* was collected from the Pleistocene of southern California, within the geographic and temporal range of *D. diegoensis*, and representing the oldest and northernmost occurrences of *D. vizcainoensis*, as more recent specimens are only found further south, in Baja California, Mexico (Mooi 1997). Wagner <u>(1970)</u> reports a collection of small to medium-sized *D. diegoensis* specimens from its type Bay Point Formation in the area of San Diego, California, that resemble *D. vizcainoensis* in alate rather than circular outline and possession of some enlarged aboral tubercles, but that still overlap in the degree of development of these characters with the larger, more typical specimens of *D. diegoensis*. In all, it seems that an ancestor-descendant relationship between the older, more northerly *D. diegoensis* and younger, more southerly *D. vizcainoensis* is highly plausible, and examples of intermediate forms linking the two species are plentiful.

These three species exist in abundance in collections and display considerable morphological variation. Interestingly, the variation present in the ancestor *D. diegoensis* appears to be partitioned into its two descendants. *D. excentricus* is generally characterized by relatively larger, rounder petals and greater eccentricity, while *D. vizcainoensis* possesses relatively smaller, more straight-sided petals and lesser eccentricity, and all of these variants can be seen in *D. diegoensis*. Test outline also varies widely, and this variation appears to have been inherited differently by the two descendant species, a pattern described in further detail in the following section on *D. gibbsii*.

### D. gibbsii as the Dendraster super-progenitor

One node with exceptionally high support is the clade descending from *D. gibbsii* (node support = 1.00 with geography, 1.00 without geography). This indicates unanimous statistical support among all topologies for *D. gibbsii* being ancestral, directly or indirectly, to *D. allisoni, D. ashleyi, D. coalingaensis, D. diegoensis, D. elsmerensis, D. excentricus, D. pacificus, D. perrini,* and *D. vizcainoensis.* This represents the majority of *Dendraster* species, including all species younger than *D. gibbsii*. Note that the interpretation of this support value is that there is relatively high support for the aforementioned taxa descending from *D. gibbsii* and for the other, excluded taxa in the dataset (*D. addicotti* and *D. jacalitosensis*) being outside this clade (i.e., a “bipartition”), though the branching structure of shallower nodes within the *D. gibbsii* clade may vary among different topologies with this bipartition.

Models of lineage diversification and preservation predict that species that give rise to multiple descendant lineages, or super-progenitors, should be sampled quite commonly in the fossil record (Wagner and Erwin 1995; Gottlieb 2004; Caetano and Quental 2023, Parins-Fukuchi 2026*b*). This appears to be an apt characterization for *D. gibbsii*, one of the oldest known *Dendraster* species. It is extremely abundant and morphologically variable, both of which are associated with resistance to extinction (Lloyd and Gould 1993; Liow 2006; Payne et al. 2011). Accordingly, *D. gibbsii* has a long temporal duration, which cladogenetic speciation models predict should be conducive to a lineage leaving many descendants (Wagner and Erwin 1995). These same models predict that wide geographic ranges should be positively associated with leaving more descendants, and there is some empirical fossil support for this (Wagner and Erwin 1995). However, an inverse relationship between geographic range and speciation propensity is also known to exist (e.g., <u>Jablonski and Roy 2003)</u>, and in theory, the traits of species that impart broad geographic range, such as dispersal ability and wide environmental tolerances, could also dampen speciation probabilities, for example, by promoting gene flow and reducing population structure (Jablonski 2008). In the case of *D. gibbsii*, it has a relatively restricted geographic range, being found almost exclusively in just a few neighbouring localities in the Coalinga district of central California. This is consistent with the latter examples, and though it is not apparent whether *D. gibbsii*’s restricted geographic range is positively associated with its speciational success, it at least implies that it was not a hindrance.

The great morphological variability of *D. gibbsii* may have played a part in its fortune as a prodigal speciator. Most of the literature on the contribution of morphological variability to diversification dynamics focuses on its role in mitigating extinction and its correlation with other factors that promote speciation, such as geographic and temporal range. However, there is some evidence that intraspecific variation, as the raw material for evolution, may itself be associated with greater diversification <u>(e.g., Webster 2007; McGee et al. 2020; Brock et al. 2021)</u>. Regardless of its effect(s) on speciation rate, consideration of morphological variation in progenitor species can provide an interesting perspective on the evolution of form across clades. Here, *D. gibbsii* presents an opportunity to evaluate how intraspecific variation is inherited across cladogenetic events. In this example, we will focus on variation in overall test outline in *D. gibbsii* and its descendants, *D. diegoensis, D. excentricus,* and *D vizcainoensis*.

Test outline in these four *Dendraster* species exhibits some degree of continuous variation, but can generally be discretized into five shape categories: round (circular/oval), truncated (rounded anteriorly and more compressed or straightened posteriorly), pyriform (elongated anteriorly and rounded posteriorly, with slight extension in the posterior paired ambulacra), subquadrate (straightened anteriorly with slight extension of the posterior paired ambulacra), and alate (slight straightening of the ambulacral regions and extension of the interambulacral regions, particularly posteriorly, creating an inverted pentagonal shape). Though the majority of *D. gibbsii* individuals are rounded or truncated in outline, a number of specimens display pyriform or subquadrate outlines, and, very rarely, an alate outline (Table 1). *D. gibbsii*’s direct descendant, *D. diegoensis*, exhibits all five outline variants, though with differing relative frequencies, such that the prevalence of subquadrate and alate outlines is greater than in *D. gibbsii*. One of *D. diegoensis*’ descendants, *D. excentricus,* exhibits a similar spread of variation, and the other, *D. vizcainoensis,* shows a much greater prevalence of the alate outline. Notably, the alate outline, which is one of the identifying characteristics of *D. vizcainoensis,* is essentially never documented in descriptions of *D. gibbsii*, and its occurrence in the latter could conceivably be reported as an “anomaly.” The breadth of variation reported here for these species can be found in samples collected from a single locality, making it likely that they occurred in the same population rather than representing geographic differentiation. The sampled variation is also presumably representative of what was present in the living population, as time-averaging is unlikely to inflate sample variance too severely (Hunt 2004*a*, *b*).

**Table 1:** Prevalence of different shape categories shown as a percentage of individuals surveyed per species.

|  | **Shape category (%)** |  |  |  |  |  |
| **Species** | **Round** | **Truncated** | **Pyriform** | **Subquadrate** | **Alate** | **n** |
|---|---|---|---|---|---|---|
| *D. gibbsii* | 28.91 | 43.75 | 10.94 | 15.62 | 0.78 | 128 |
| *D. diegoensis* | 28.24 | 22.35 | 8.24 | 32.94 | 8.24 | 85 |
| *D. excentricus* | 28.07 | 14.04 | 19.30 | 26.32 | 12.28 | 57 |
| *D. vizcainoensis* | 2.44 | 0.00 | 12.20 | 7.32 | 78.05 | 41 |

The shared and overlapping variation in outline and many other traits across these and other *Dendraster* species is consistent with a widespread pattern of polymorphisms recurring across species within a clade (Jamie and Meier 2020). In fact, there is abundant evidence that intraspecific variation can be maintained over significant stretches of time and be inherited across speciation events (Owen 1966; Reyment and Van Valen 1969; Gould 1988; Golding 1992; Kliman and Hey 1993; Klein et al. 1998; Gray and McKinnon 2007; Hittinger et al. 2010; Jamie and Meier 2020; Parins-Fukuchi 2025, 2026*a*). The pattern described here could be the result of cladogenetic filtering that alters the relative frequencies of standing variation already present in the ancestral population, in contrast to a scenario where the origination of new species coincides with the appearance of new morphologies. Standing variation is a key ingredient for adaptive evolution, even representing a more ready resource for responding to selection than *de novo* mutation (Wagner and Altenberg 1996; Sniegowski and Murphy 2006; Barrett and Schluter 2008; Schluter and Conte 2009; Powell et al. 2012; Thompson et al. 2019). As selection cannot act on a phenotype unless it exists in the first place, novel morphologies that come to characterize nascent species, such as the alate outline of *D. vizcainoensis,* are likely to have already arisen anagenetically in an ancestral population. Descendant species are often recognized by the degree of displacement in their *average* phenotype from that of their ancestral or sister taxon. A full understanding of the evolution of form requires that we consider the full breadth of morphological variation transmitted from ancestors to descendants, as well as the ancestral context under which certain phenotypes arose before they were widespread. This perspective, and an accompanying serious contemplation of developmentally “anomalous,” even “teratological” forms, has already been fruitful for studying the trajectory of morphological diversification <u>(e.g., Alberch 1980; Beadle 1989; McCune and Carlson 2004</u>).

It is unclear what functional consequences may exist for these different test outlines. Most of the research on the ecological significance of test shape focuses on the height of the test as it pertains to epifaunality and stability in hydrodynamically energetic environments (Seilacher 1979; Telford 1981). It is possible, given that they occur in single populations, that the different outlines arise from functionally neutral variation in skeletal development. A model of plate growth in the sand dollar *Echinarachnius parma* shows that the greater relative growth rate of certain interambulacral plates forms distinct growth centers beyond the tips of the petals, resulting in the indented test outline characteristic of this and other species (Zachos 2015), raising the possibility that analogous variation in the relative growth rate of other plate regions could underlie other differences in outline. Furthermore, the relative growth rate in the anterior and posterior regions is known to shift during ontogeny in *E. parma*, where early skeletal growth occurs predominantly in the anterior region and is later balanced out by a switch to more rapid growth in the posterior region (Beadle 1989). Variation in adult morphology via modulation of relative growth rates in different test regions could arise through heterochronic processes, which are known to be common in clypeasteroids and already believed to be important in the evolution of *Dendraster*’s eccentricity (Mooi 1988; Beadle 1989; Mooi 1997). Shifts in the relative frequencies of outline variants could have ultimately been caused by shifts in the prevalence of different growth modes. It is unclear whether such ontogenetic changes are more likely to have occurred neutrally or are better explained by their functional relationship to ecologically important variables such as growth rate or feeding efficiency. Inquiry into the potential ecological significance and fitness implications of test outline may shed further light on how this trait has evolved across the *Dendraster* clade.

#### Interpretation of biogeographic distributions on the tree

Mapping the geographic distributions of *Dendraster* species onto the inferred tree, a few observations can be made. The earliest-appearing *Dendraster* species are found predominantly in central California (Region 2). The diversity of extinct taxa also appears to be greatest in this region (seven species), followed by southern California (Region 3, six species) and Baja California (Region 4, four species), creating a gradient of decreasing diversity toward the south. The northernmost Region 1 is represented by only two species, *D. gibbsii* and *D. excentricus*, though these constitute unrelated, independent invasions of this region; the former are fossil occurrences from the early Pliocene Purisima Formation in the Santa Cruz area (Pack 1909; Wagner 1970), while the latter are recent only (Beadle 1991).

The patterns observable from this analysis are consistent with and extend Beadle’s detailed account of the biogeographic history of the dendrasterids (<u>1991</u>). He notes that this group originated in central California, where their present diversity is also greatest, and spread first southward to Baja California, then Northward to Alaska, the latter being attributable exclusively to recent populations of *D. excentricus*. The species-specific geographic distributions of the taxa in this tree build upon on these observations, seeming to depict a history where the southern expansion of the genus occurred through the movement of multiple species in parallel colonisation events, in contrast to the sole involvement of *D. excentricus* in the more recent northern expansion. A more fine-scale, quantitative analysis of the movement of individual populations and species through time would likely be necessary to make more definitive statements regarding the biogeographic patterns associated with speciation in *Dendraster*, but some preliminary speculation can be done here.

Based on the inferred tree topology, *D. allisoni, D. ashleyi, D. diegoensis, D. elsmerensis,* and *D. pacificus* represent independent dispersals into the southern Regions 3 and 4 (southern California and Baja California) from a progenitor that inhabited or presumably inhabited Region 2 (central California). Beadle <u>(1991)</u> suggested that the southern expansion of *Dendraster* was determined by climatic factors, where cooling through the Pliocene allowed the temperate *Dendraster* to finally reach Baja California, which had previously been tropical. One could imagine, then, that multiple lineages dispersed southward and speciated when the conditions became appropriate. Most of these cladogenetic events lack evidence for geographic or temporal overlap between ancestor and descendant. Though this could be due to gaps in sampling, it is possible that the disjointed pattern is biologically real, and attributable to dispersal and rapid evolution in peripheral isolates, in the spirit of quantum evolution and punctuated equilibrium (Simpson 1944; Eldredge and Gould 1972). On its own, a lack of significant temporal overlap between putative ancestor and descendant could also indicate anagenetic transformation within a lineage; however, their disjointed spatial distribution makes this seem less likely, a further testament to the value of geographic information for distinguishing between different modes of speciation.

*D. diegoensis* apparently then went on to diversify further *in situ* in the south. Its descendants, *D. excentricus* and *D. vizcainoensis*, have their earliest known occurrences in the Pleistocene of southern California, overlapping with the range of *D. diegoensis*. *D. vizcainoensis* appears to have since been extirpated from this region, as recent occurrences only exist further south, in Baja California (Mooi 1997). As for *D. excentricus,* though its earliest records are from the Pleistocene of southern California, its present-day range encompasses nearly the entire Pacific Coast of North America, from Alaska to Baja California Sur (Beadle 1991). Though it is difficult to say with certainty, the geographic overlap of these two species with each other, as well as with their progenitor, near the time of their origination, is more suggestive of a vicariant type of speciation. This could have occurred due to the appearance of some land barrier, for instance, the uplifting of the Transverse Ranges in southern California separating the Ventura basin from Los Angeles (Winterer and Durham 1962). Another possible cause could be ecological speciation. For instance, the response of planktonic echinoid larvae to settlement cues, such as water turbulence, is known to vary between sister species of echinoids (Hodin et al. 2020), as well as between populations of living *D. excentricus* (Hodin et al. 2018). This represents a potential mechanism for population differentiation and ultimately speciation across a bathymetric gradient that could create nascent allopatry at a fine scale, even in the absence of defined geographic barriers to gene flow and larval dispersal, and with the semblance of sympatry at a broader scale. Though only rough speculation about the speciation and movement of *Dendraster* species can be made here, this group displays interesting biogeographic, ecological, and evolutionary patterns that warrant further study.

#### On the utility of incorporating biogeographic data into phylogenetic inference

This statistical summation of a large body of taxonomic work lends support to some previously proposed relationships and provides insight into the evolutionary history of a strange and eccentric echinoid group. This is also among the first quantitative phylogenetic reconstructions of a fossil clade to leverage all available morphological, stratigraphic, and geographic evidence. In clades where the sampling is relatively complete, and recovered geographic distributions likely meaningful as a result, if we expect sister species to have once been part of a single population and for descendant populations to have some continuous history with their ancestor, then geographic discontinuity between taxa inferred to be closely related demands some kind of explanation, evolutionary or otherwise. By allowing geography to comment on the topology of the tree, we can obtain a more holistic picture of evolutionary history with the signal that emerges across all lines of evidence. The inclusion of geographic data also adds another dimension to the inference and interpretation of ancestor-descendant relationships with information not carried by solely stratigraphic data, such as geographic displacement and asymmetry of range size, that can be corroborated by the distribution of phenotypic and/or molecular data across taxa.

Here, the addition of geography does not change the best topology inferred from the tree search, though it does slightly change the composition of tree-space around the best tree (Figs S1, S2). The two tree searches obtaining the same maximum likelihood topology may have occurred because a single geographic character does not outweigh the signal present in the rest of the morphological data, and/or because the geographic and morphological data are congruent enough with one another to support the same topology. Across tree-space and between the two tree searches, certain highly supported nodes remained constant while others varied. Changes in the composition of tree-space between the two searches with the addition of only a single geographic character implies that some of the nodes resolved based on morphology and stratigraphy alone were tenuous to begin with. In a case such as this, where the geographic data is not likely to be highly misleading due to extinctions and range shifts, it could provide the phylogenetic information necessary to effectively resolve those nodes. We would argue, then, that there is no reason not to include geographic data when it is available and of reasonable quality. At worst, it fails to overturn relationships based on morphological data, and at best, can provide clarity where the morphological evidence was already equivocal. Though the method described here makes many simplifications, it is a novel approach to utilizing geography for phylogenetic reconstruction, and is one step forward in the burgeoning field of truly total-evidence inference of evolutionary relationships (e.g., <u>Landis et al. 2021</u>).

## Acknowledgements

We wish to thank A. Cutter, D. Evans, E. Hagen, L. Mahler, H. Rodd, E. Vargas-Parra, and T. Wildeboer for conversations, feedback, and advice that improved the manuscript. We also wish to thank A. Hendy, J. Hook, and A. Jones of the Natural History Museum of Los Angeles County Invertebrate Paleontology collection, and A. Dineen of the University of California Museum of Paleontology, for support with museum collections visits, and T. Sydor for assistance with specimen imaging. This research was supported by Natural Sciences and Engineering Research Council of Canada (NSERC) Discovery Grant RGPIN-2024-06289 awarded to T.P.F. and the NSERC Canada Graduate Research Scholarship – Doctoral award awarded to M.M.S.

## Author Contributions

M.M.S.: Conceptualization (lead), Methodology, Software, Formal analysis, Investigation, Data curation, Writing — original draft, Writing — review & editing, Visualization, Funding acquisition.

T.P.-F.: Methodology, Investigation, Writing — review & editing, Supervision, Funding acquisition.

## Data availability statement

The morphological and geographic character matrix, stratigraphic ranges, and literature sources for the data are available in the supplement. Code implementing the GLC and HR97 models is available in the “main_single_tree_like2.py” script maintained and hosted on GitHub (https://github.com/krakebolle/stratoML.git, commit number e0d3a62).

