## Supplemental document and figures for "The evolution of ancestral variation and geographic ranges across the phylogeny of fossil *Dendraster*"

*Corresponding author: michelle.su@mail.utoronto.ca

### 1. **Justification of operational taxonomic units (OTUs)**

The taxonomic choices made for this phylogenetic analysis are based on information accumulated in the process of preparing this publication and coding the phylogenetic matrices. This includes taxonomic descriptions, studies of evolutionary change and ecologically based variation in extinct and extant *Dendraster* species, and firsthand observations of museum specimens housed in the Natural History Museum of Los Angeles County Invertebrate Paleontology collection (LACMIP) and the University of California Invertebrate Paleontology collections at Berkeley (UCMP). The most recent taxonomic revision of the extinct AND extant species was Wagner’s unpublished PhD thesis (1970), and this thesis is treated as the most current resource for any ambiguities that may exist.

#### *Dendraster addicotti*

This species was described relatively recently (Wagner 1970), making it difficult to corroborate the information from its description with other sources. However, the authors have found two uncatalogued specimens at LACMIP (LACMIP locality ID 247) that match Wagner’s description of the species and that were collected from its type Pancho Rico formation, and which may reasonably be concluded to be attributable to the same species and thus facilitate its inclusion in this dataset. The exceptionally eccentric and widened morphology of this species, coupled with its very old, Late Miocene-Early Pliocene age, make it a distinct and interesting species to include in this phylogenetic analysis. Further study of this species could shed light on the origin *Dendraster*, which has long puzzled students of this system.

#### *Dendraster allisoni*

*D. allisoni* was also described relatively recently by Wagner (1970). This species looks qualitatively distinct from other *Dendraster*, with slightly more rounded and “teardrop-shaped” petals and a very round test shape. *D. allisoni* is sampled from Baja California alongside a “*Merriamaster”* species, *D. blakei*, within the same localities. These two species look extremely similar and differ only in size and traits that covary allometrically with size, such as relative size of the petals and tubercles. Given that the paedomorphosis characteristic of “*Merriamaster”* entails a suite of parallel changes in ontogenetically and allometrically associated traits, we do not believe that *D. blakei* is sufficiently distinct from *D. allisoni*, and that the two named taxa likely represent different sizes or stages of development in a single species.

#### *Dendraster ashleyi*

The polymorphism of this species in the dataset captures the variation represented by the two subspecies *D. ashleyi ashleyi* and *D. ashleyi ynezensis*. Some authors have suggested that *D. ashleyi* and *D. gibbsii* are not distinct enough to be separate species, but we believe that their separation is warranted, as they differ systematically in test thickness. They are allied only by extreme eccentricity and the resulting asymmetry of petal size/shape, which is a trait that is quite variable within and among *Dendraster* species and not very reliable as the sole basis for species delimitation (Raup 1956; Stanton et al. 1979).

#### *Dendraster diegoensis*

*D. diegoensis* and *D. venturaensis* were originally described as two subspecies of *D. diegoensis.* Generally, the forms attributed to *D. venturaensis* from the Ventura Basin differ only in being slightly larger, heavier, and more aborally elevated/inflated than *D. diegoensis* from the San Diego area. However, they exhibit such overlapping and intergrading variation that it does not seem justified to split them into separate species.

#### *Dendraster elsmerensis*

Originally reported as a bizarrely old, early Pliocene occurrence of *D. excentricus* from the Pico formation in Elsmere Canyon near Newhall, California, it was later redescribed as a separate species by Durham (1949). More recently, the Pico formation has been described as Plio-Pleistocene in age (Buczek et al. 2021; Hughes et al. 2022). *D. elsmerensis’* location, age, and morphology could all suggest a potential intermediate between the exceptionally large, highly domed, minimally-eccentric *D. diegoensis* and the rest of *Dendraster*. Unfortunately, we have only been able to image a few fragmented specimens of this species, and further sampling would be illuminating.

#### *Dendraster excentricus*

Descriptions of the subspecies *D. excentricus* *elongatus* suggest a similarity to D*. vizcainoensis* in the possession of broad, straight, symmetrical petals, lesser eccentricity, and alate/inverted pentagonal outline (Grant and Hertlein 1938; Wagner 1970). The southern occurrence of this subspecies in Baja California also overlaps with the distribution of *D. vizcainoensis*. It is uncertain whether these observations may actually represent individuals of the latter species, or whether they are indeed specimens of *D. excentricus*, with morphological similarity to *D. vizcainoensis* resulting from a shared plastic response to some aspect(s) of the environment, such as warm temperature. Another possibility is that there is gene flow or introgression between these two species. Regardless, here, the subspecies *D. excentricus* elongatus is subsumed within the morphological range of the highly variable *D. excentricus*.

#### *Dendraster gibbsii* and *Dendraster coalingaensis*

An excellent discussion of the variation within and between these two species can be found in Stanton *et al*. (1979). To summarize briefly, though the two species each have several named subspecies, each has such a limited geographic and temporal distribution and commonly co-occur with one another and with typical forms of the two species. We agree with Stanton *et al*.’s conclusion that these subspecific forms express the range of variability within the two species rather than distinct species. We also agree with their conclusion that *D. coalingaensis* and *D. gibbsii*, which intergrade morphologically with no clear break, are not distinct taxa either, and believe that they represent anagenetic evolution within a single lineage from the older and more eccentric *D. gibbsii* to the younger and less eccentric *D. coalingaensis*. Finally, as they anticipated, both names continue to be used, including in this publication, and we believe there is still some utility in recognizing these extremes on the morphological continuum, particularly in phylogenetic analyses that accommodate direct ancestor-descendant relationships.

#### *Dendraster jacalitosensis*

As described in the main text, *D. jacalitosensis* and *D. addicotti* may be similar enough to warrant synonymization. However, as the authors were unable to obtain any specimens for imaging, we are unable to make this judgement at present. Given that this species is described from the Jacalitos formation and therefore not overlapping completely with the Pancho Rico collections of *D. addicotti,* we have chosen to follow the precedent set by Wagner (1970) and most other previous texts, which treat it as a legitimate species.

#### *Dendraster pacificus*

Several species of *“Merriamaster*” have been described from the strata in the area of Cedros Island, Baja California. *D. israelskyi*, *D. jordani, D. kewi*, and *D. pacificus* are here lumped into a single taxonomic unit, as they occur in the same strata at the same localities, and exhibit significant and intergrading variation, such that it is difficult or even impossible to reliably distinguish them. Wagner (1970) recognized the difficulty in distinguishing between these species, exacerbated by the fact that there are no large collections of any of them and much of the material is poorly preserved, but concluded that it appears more useful to recognize separate taxa. We opted not to split them for this analysis. It is highly likely that they would be resolved as being closely related but lacking sufficient information to reliably resolve them any more than that, and we deem this not worth the added noise and computational time that splitting them would entail.

#### *Dendraster perrini*

Durham (1978) synonymized *D. arnoldi* and *D. perrini* into a single species that exhibits polymorphism in the relative size and heterogeneity of the tubercles. See this publication for a detailed and interesting study of anagenetic change in the relative frequency of these variants over the lineage’s duration.

#### *Dendraster vizcainoensis*

*D granti, D. mexicanus* and *D. rugosus* are all lumped under the senior synonym, *D. vizcainoensis*, as suggested by Mooi (1997). *D. casseli* is also assumed to be a junior synonym, as Wagner (1970) stated that there is “little doubt” that *D. casseli*, *D. granti*, and *D. vizcainoensis* represent a single stock. The five species are not consistently distinguishable and likely represent variation within a single species. Furthermore, the described morphological affinity of *D. casseli* with *D. diegoensis* (Grant and Hertlein 1938; Wagner 1970) and *D. granti* (Wagner 1970), i.e. *D. vizcainoensis*, as well as the geographic overlap of their occurrences in the Los Angeles and Baja California Sur areas, leads us to suspect that some specimens attributed to *D. casseli* may just represent smaller and morphologically intermediate forms of *D. vizcainoensis* and/or *D. diegoensis*.

### Excluded species

#### *D. cedrosensis, D. pentagonalis, D. raupi,* and *D. kilmeri*

Several species have been described from Cedros Island and the roughly equivalent strata of mainland Baja California. *D. cedrosensis* and *D. pentagonalis* were both originally described by Isralesky (1923). We have been unable to obtain this publication. Every subsequent description of *D. cedrosensis* has not included an image of it, and we were unable to obtain any museum specimens of this species. *D. raupi* was described relatively recently by Wagner (1970), based on mostly whole but slightly crushed specimens, but we were also unable to find any museum specimens of this species to image. It is described as being similar to *D. cedrosensis*, which we are unable to confirm. Wagner (1970) also described *D. kilmeri*, stating that it is “with little doubt” closely related to *D. pentagonalis,* and also comparable to *D. cedrosensis*. She also remarked that *D. kilmeri* exhibits significant morphological variation. We were able to obtain a few images of *D. pentagonalis* and *D. kilmeri* and agree that these species are quite variable and similar to each other. Overall, as these species are all similar to one another and co-occurring, it seems likely that they are oversplit, but until more information becomes available to us, a revision of these taxa is out of our reach, and we opt to exclude them all from this analysis.

#### *D. sullivani* and *D. weaveri*

Durham and Morgan (1978) described two species from lower Pliocene strata of the Purisima Formation near San Gregorio Beach in northern California. The only specimens of these species we were able to find were highly fragmented, and with their descriptions being relatively recent, we are unable to corroborate them with any other sources. Therefore, we chose not to include these species in the present analysis.

*D. weaveri* was described by Durham and Morgan as a “*Merriamaster.*” This would make it older than any other known “*Merriamaster*” species, which are all Mid-Late Pliocene or younger, which led them to suggest that it may represent the ancestral stock of the taxon. This would be incongruent with the origin of “*Merriamaster*” from *D. coalingaensis* recovered in this analysis. Its Early Pliocene age makes it older than *D. coalingaensis*, and the northern California provenance of *D. weaveri* falls outside the sampled range of *D. coalingaensis* and all other known “*Merriamaster*” forms, which are all found in central and/or southern California. It is possible that there are unsampled older *D. coalingaensis* from more northern localities that would bridge this gap, but given the relatively high quality of the Neogene clypeasteroid fossil record in California (Valentine 1989; Beadle 1991), this seems unlikely. A more plausible explanation that has been proposed is that *D. weaveri* does not represent a “*Merriamaster*” at all, and that the specimens ascribed to this species are actually small individuals of the co-occurring *D. sullivani* (Beadle 1991). This is similar to the situation described above for *D. allisoni* and *D. blakei*, and both demonstrate the arbitrariness of attributing forms to “Merriamaster”, which is defined by paedomorphosis and therefore a suite of parallel morphological changes that may obscure phylogenetic signal.

#### *D. terminalis*

This species was revised by Mooi (1997), with the junior synonym *D. laevis* (Clark 1948) referring to adult forms of a species originally described as *Echinocyamus terminalis* (Grant and Hertlein, 1938) based on juvenile specimens. The odd morphology of this species is, in the authors’ opinion, more suggestive of the northwestern Pacific *Scaphechinus* than *Dendraster.* The combination of marginal periproct, slight anterior eccentricity, symmetrical petals, and rounded anterior with slightly “triangular” posterior outline all contrast with typical *Dendraster*, which may differ in one or a few of these traits, but not all simultaneously. As this species is known only from recent specimens and lacks a fossil record, it is difficult to make more robust hypotheses regarding its origin. That being said, the lack of fossil record may itself be suggestive of an unrecorded trans-Pacific immigration from an ancestral *Scaphechinus,* given that the other members of this latter genus are found, including as fossils, along the coasts of Taiwan, Japan, Korea, and Russia*.* However, further taxonomic revision of this species is beyond the scope of this publication. Even if *D. terminalis* turns out to be a true *Dendraster*, its unique combination of autapomorphies (Mooi 1997) and exclusively Recent range mean that its placement will have little impact on the rest of the tree and inferred ancestor-descendant relationships, so its exclusion does not meaningfully impact the main conclusions of our analysis.

2. **Literature sources consulted for morphological, stratigraphic, and/or geographic information**

Addicott WO, Emerson WK. 1959. Late Pleistocene Invertebrates from Punta Cabras, Baja California, Mexico. American Museum Novitates. 1925

Adegoke S. 1966. Stratigraphy and paleontology of the Neogene formations of the Coalinga region, California [Ph.D.]. University of California.

Arnold R. 1903. The Paleontology and Stratigraphy of the Marine Pliocene and Pleistocene of San Pedro, California. Vol 3. (Memoirs of the California Academy of Sciences).

Arnold R. 1909. Paleontology of the Coalinga District, Fresno and Kings Counties, California. United States Department of the Interior. Geological Survey Report No.: 396.

Arnold R, Anderson R. 1907. Geology and oil resources of the Santa Maria oil district, Santa Barbara County, California. United States Department of the Interior. Geological Survey Report No.: 322.

Arnold R, Anderson R. 1910. Geology and oil resources of the Coalinga district, California. United States Department of the Interior. Geological Survey Report No.: 398.

Clarence A. Hall, Corbató CE. 1967. Stratigraphy and Structure of Mesozoic and Cenozoic Rocks, Nipomo Quadrangle, Southern Coast Ranges, California. Geological Society of America Bulletin. 78:559–582

Clark HL. 1948. A report on the echini of the warmer eastern Pacific, based on the collections of the *Velero III*. The University of Southern California Publications. 8(5) (Allan Hancock Pacific Expeditions).

Clark WB, Twitchell MW. 1915. The Mesozoic and Cenozoic Echinodermata of the United States. Vol 54 U.S. Government Printing Office. (Monographs of the United States Geological Survey).

Dall WH. 1909. Contributions to the Tertiary paleontology of the Pacific coast, I. The Miocene of Astoria and Coos Bay, Oregon. United States Department of the Interior. Geological Survey Report No.: 59.

Durham DL, Addicott WO. 1965. Pancho Rico Formation, Salinas Valley, California. United States Department of the Interior. Shorter Contributions to General Geology Report No.: 524- A.

Durham JW. 1949. *Dendraster elsmerensis* Durham, n.sp. American Journal of Science. 247:49–62

Durham JW. 1978. Polymorphism in the Pliocene sand dollar *Merriamaster* (Echinoidea). Journal of Paleontology. 52(2):275–286

Durham JW, Morgan SR. 1978. New sand dollars (Echinoidea) of the genera *Merriamaster* and *Dendraster* from Purisima Formation, California. Proceedings of the California Academy of Sciences. 41(11):297–305

Emerson WK. 1980. Invertebrate faunules of the Late Pleistocene age, with zoogeographic implications, from Turtle Bay, Baja California Sur, Mexico. The Nautilus. 94(2):67–89

Emerson WK, Hertlein LG. 1964. Invertebrate megafossils of the Belvedere expedition to the Gulf of California. Transactions of the San Diego Society of Natural History. 13(17):333–368. <https://doi.org/10.5962/bhl.part.9600>

Galloway AJ. 1977. Geology of the Point Reyes Peninsula, Marin County, California. California Division of Mines and Geology. Report No.: 202.

Gester GC. 1917. Geology of a Portion of the McKittrick District, a Typical Example of the West Side San Joaquin Valley Oil Fields, and a Correlation of the Oil Sands of the West Side Fields. Proceedings of the California Academy of Sciences. VII(9):207–227 (Fourth).

Grant US IV, Hertlein LG. 1938. The West American Cenozoic Echinoidea. Vol 2 University of California Press. (Publications of the University of California at Los Angeles in Mathematical and Physical Sciences).

Hall CA. 1962. Evolution of the echinoid genus *Astrodapsis*. University of California Press. (University of California Publications in Geological Sciences).

Hertlein LG. 1933. Additions to the Pliocene fauna of Turtle Bay, Lower California, with a note on the Miocene diatomite. Journal of Paleontology. 7(4):439–441

Hertlein LG, Grant US IV. 1944. The geology and paleontology of the marine Pliocene of San Diego, California. Part 1, Geology. Vol 2. (Memoirs of the San Diego Museum of Natural History).

Hertlein LG, Grant US IV. 1960. The geology and paleontology of the marine Pliocene of San Diego, California. Part 2A, Paleontology (Coelenterata, Bryozoa, Brachiopoda, Echinodermata). Vol 2. (Memoirs of the San Diego Museum of Natural History).

Jordan EK, Hertlein LG. 1926. Contribution to the geology and paleontology of the Tertiary of Cedros Island and adjacent parts of Lower California. Proceedings of the California Academy of Sciences. 15(14):409–464 (Fourth).

Kanakoff GP, Emerson WK. 1959. Late Pleistocene invertebrates of the Newport Bay area, California. Contributions in science (Los Angeles, California). 31:1–47. <https://doi.org/10.5962/p.214243>

Kew W. 1920. Cretaceous and Cenozoic echinoidea of the Pacific coast of North America. Bulletin of the Department of Geology. 12(2)

Kew WSW. 1924. Geology and oil resources of a part of Los Angeles and Ventura Counties, California. United States Department of the Interior. Geological Survey Report No.: 753.

Kohl RF. 1974. A New Late Pleistocene Fauna from Humboldt County, California. The Veliger. 17(2):211–219

Martin B. 1916. The Pliocene of Middle and Northern California. Bulletin of the Department of Geology. 9(15):215–259

Merriam JC. 1899. The Tertiary sea-urchins of Middle California. Proceedings of the California Academy of Sciences. 1(5) (Geology).

Mooi R. 1997. Sand dollars of the genus <i>Dendraster<i/> (Echinoidea: Clypeasteroida): phylogenetic systematics, heterochrony, and distribution of extant species. Bulletin of Marine Science. 61(2):343–375

Pack RW. 1909. Notes on Echinoids from the Tertiary of California. University of California Publications. 5(18):275–283 (Bulletin of the Department of Geology).

Pressler ED. 1929. The Fernando group in the Las Posas-South Mountain district, Ventura County, California. Bulletin of the Department of Geological Sciences. 18(13):325–345

Reagan AB. 1917. Archaeological Notes on Western Washington and Adjacent British Columbia. Proceedings of the California Academy of Sciences. 7(1):1–31 (Fourth).

Remond A. 1863. Description of two Species of Scutella. Proceedings of the California Academy of Sciences. 3:13–17

Rowland RW. 1972. Paleontology and Paleoecology of the San Diego Formation in northwestern Baja California. Transactions of the San Diego Society of Natural History. 17(3)

Santillán M, Barrera T. 1930. Las posibilidades petroliferas en la costa occidental de la Baja California, entre los paralelos 30° Y 32° de latitud norte. Anales del Instituto Geológico de México. 5

Smith JP. 1919. Climatic relations of the Tertiary and Quaternary faunas of the California region. Proceedings of the California Academy of Sciences. 9(4):123–173 (Fourth).

Wagner CD. 1970. Evolution Among Some Clypeasteroid Echinoids [Doctor of Philosophy in Paleontology]. University of California.

Wagner CD. 1974. Fossil and recent sand dollar echinoids of Alaska. J Paleontol. 48(1)

Waterfall LN. 1929. A contribution to the paleontology of the Fernando group, Ventura County, California. University of California Publications in Geological Sciences. 18(3):71–92

Weaver CE. 1908. New echinoids from the Tertiary of California. Bulletin of the Department of Geology. 5(17):271–274

Winterer EL. 1956. Geology of southeastern Ventura Basin, Los Angeles County, California. United States Geological Survey Report No.: 398.

Winterer EL, Durham DL. 1962. Geology of Southeastern Ventura Basin Los Angeles County California. United States Department of the Interior. Shorter Contributions to General Geology Report No.: 334- H.

Woodring WP, Bramlette MN. 1950. Geology and Paleontology of the Santa Maria District, California. United States Department of the Interior. Geological Survey Report No.: 222.

Woodring WP, Bramlette MN, Kew WSW. 1946. Geology and paleontology of Palos Verdes Hills, California. United States Department of the Interior. Geological Survey Report No.: 207.

Woodring WP, Stewart R, Richards RW. 1940. Geology of the Kettleman Hills oil field, California: stratigraphy, paleontology, and structure. United States Department of the Interior. Geological Survey Report No.: 195.

### 3. **Additional sources consulted for delimitation of stratigraphic time bins and/or geographic regions**

Buczek AJ, Hendy AJW, Hopkins MJ, Sessa JA. 2021. On the reconciliation of biostratigraphy and strontium isotope stratigraphy of three southern Californian Plio-Pleistocene formations. GSA Bulletin. 133(1–2):100–114. <https://doi.org/10.1130/B35488.1>

Cohen K, Harper D, Gibbard P, Car N. 2025. The ICS international chronostratigraphic chart this decade. Episodes Journal of International Geoscience. 48(1):105–115. <https://doi.org/10.18814/epiiugs/2025/025001>

Hall CA. 2002. Nearshore marine paleoclimatic regions, increasing zoogeographic provinciality, molluscan extinctions, and paleoshorelines, California: late Oligocene (27 Ma) to late Pliocene (2.5 Ma). Vol 357 Geological Society of America.

Hughes A et al. 2022. Tectonic controls on Quaternary landscape evolution in the Ventura basin, southern California, USA, quantified using cosmogenic isotopes and topographic analyses. GSA Bulletin. 134(9–10):2245–2266. <https://doi.org/10.1130/B36076.1>

Scheirer AH, Magoon LB. 2007. Age, Distribution, and Stratigraphic Relationship of Rock Units in the San Joaquin Basin Province, California. In: Petroleum Systems and Geologic Assessment of Oil and Gas in the San Joaquin Basin Province, California. (U.S. Geological Survey Professional Paper).

Weaver CE et al. 1944. Correlation of the marine Cenozoic formations of western North America. Geological Society of America Bulletin. 55(5):569–598. <https://doi.org/10.1130/GSAB-55-569>

### 4. **Supplemental figures**

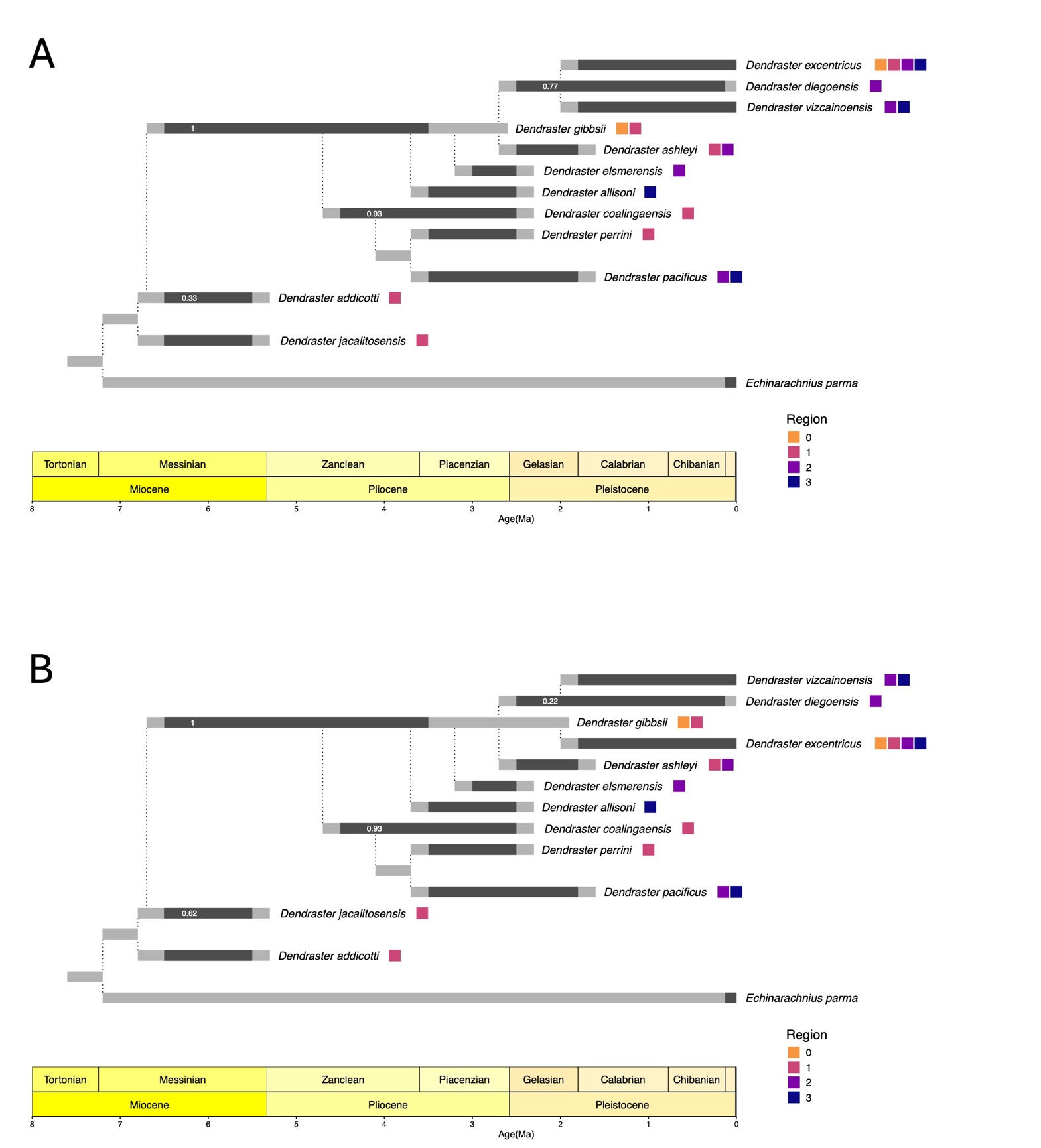

*Figure S1.* The second (A) and third (B) best tree topologies by AIC weight retained from the tree search performed WITH geography.

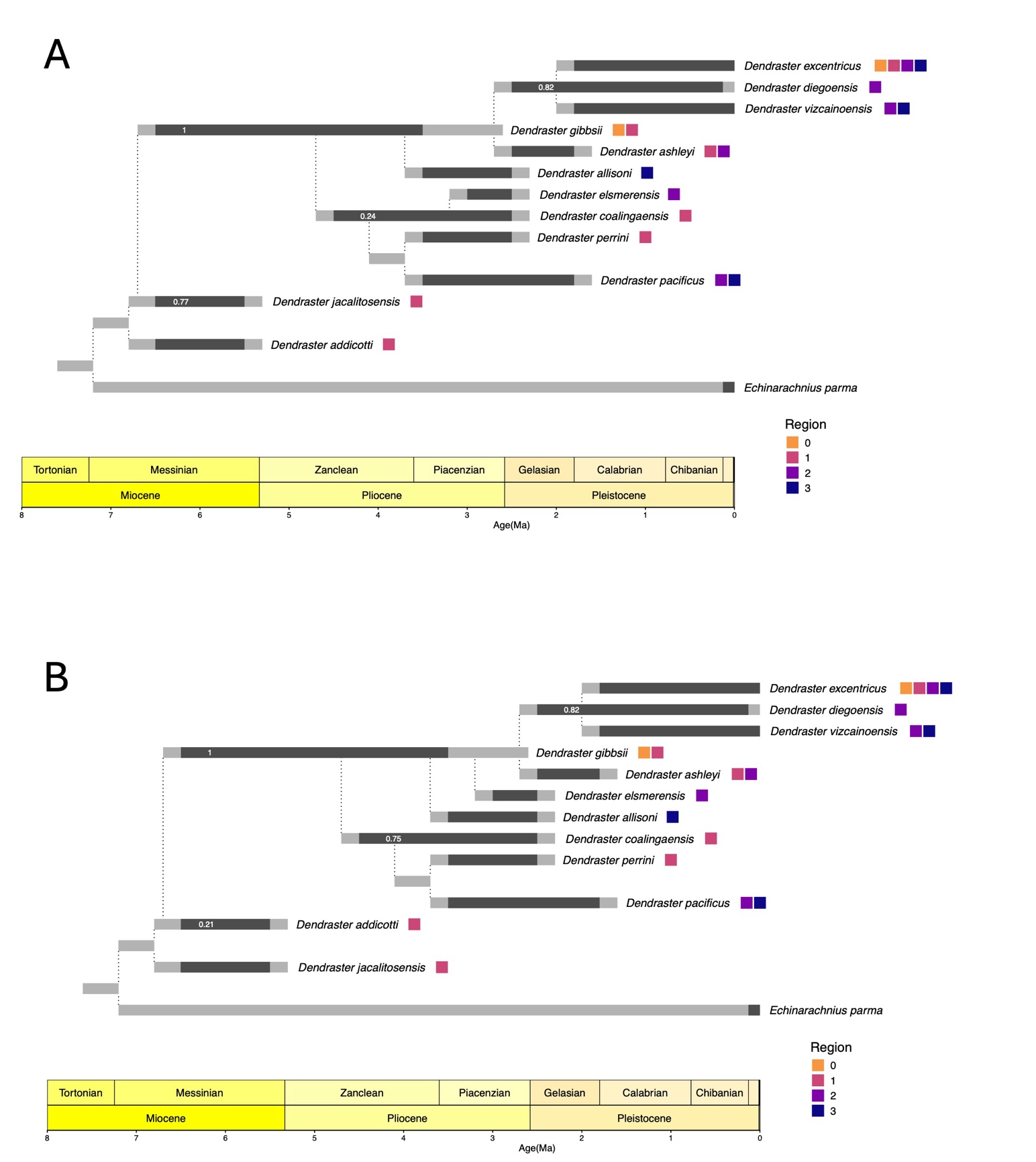

*Figure S2.* The second (A) and third (B) best tree topologies by AIC weight retained from the tree search performed WITHOUT geography.

### 5. **Literature Cited**

Beadle, S. C. 1991: The biogeography of origin and radiation: dendrasterid sand dollars in the northeastern Pacific. Paleobiology 17:325–339.

Buczek, A. J., A. J. W. Hendy, M. J. Hopkins, and J. A. Sessa. 2021: On the reconciliation of biostratigraphy and strontium isotope stratigraphy of three southern Californian Plio-Pleistocene formations. GSA Bulletin 133:100–114.

Clark, H. L. 1948: A report on the echini of the warmer eastern Pacific, based on the collections of the *Velero III*. The University of Southern California Publications 8.

Durham, J. W. 1949: *Dendraster elsmerensis* Durham, n.sp. American Journal of Science 247:49–62.

———. 1978: Polymorphism in the Pliocene Sand Dollar *Merriamaster* (Echinoidea). Journal of Paleontology 52:275–286.

Durham, J. W., and S. R. Morgan. 1978: New sand dollars (Echinoidea) of the genera *Merriamaster* and *Dendraster* from Purisima Formation, California. Proceedings of the California Academy of Sciences 41:297–305.

Grant, U. S., IV, and L. G. Hertlein. 1938: The West American Cenozoic Echinoidea. Publications of the University of California at Los Angeles in Mathematical and Physical Sciences 2:1–225.

Hughes, A., D. H. Rood, D. E. DeVecchio, A. C. Whittaker, R. E. Bell, K. M. Wilcken, L. B. Corbett, P. R. Bierman, B. J. Swanson, and T. K. Rockwell. 2022: Tectonic controls on Quaternary landscape evolution in the Ventura basin, southern California, USA, quantified using cosmogenic isotopes and topographic analyses. GSA Bulletin 134:2245–2266.

Mooi, R. J. 1997: Sand dollars of the genus *Dendraster* (Echinoidea: Clypeasteroida): Phylogenetic systematics, heterochrony, and distribution of extant species. Bulletin of Marine Science 61:343–375.

Raup, D. M. 1956: Dendraster; a problem in echinoid taxonomy. Journal of Sedimentary Research 26:193–0.

Stanton, R. J., J. R. Dodd, and R. R. Alexander. 1979: Eccentricity in the clypeasteroid echinoid *Dendraster* : environmental significance and application in Pliocene paleoecology. Lethaia 12:75–87.

Valentine, J. W. 1989: How Good was the Fossil Record? Clues from the California Pleistocene. .

Wagner, C. D. 1970: Evolution Among Some Clypeasteroid Echinoids.Doctor of Philosophy in Paleontology, University of California, Berkeley, Californiapp.
